# Calibrated Drug-Target Interaction Prediction via Frozen Chemical and Protein Foundation Models

**DOI:** 10.64898/2026.12.14.773747

**Authors:** Aliya Jemal Getahun, Bibars Amangeldy, Zhanel Baigarayeva, Nurdaulet Tasmurzayev, Assiya Boltaboyeva, Edwin Chang, Naoya Maeda-Nishino, Ralf Seepold, Baglan Imanbek

## Abstract

Computational prediction of drug–target interactions is now routine in early discovery, but the scores these models produce are reported as rankings rather than as probabilities, and their reliability as probabilities is almost never measured. This matters because a screening decision commits reagents and assay time against a predicted confidence, not against a rank. Here we propose AEGIS-DTI, which pairs two frozen foundation encoders, ChemBERTa for the drug SMILES string and ESM-2 for the protein sequence, with a supervised fusion head and a probability calibrator selected on validation data alone. On the BioSNAP benchmark it reaches a test AUROC of 0.924 under random pairing and retains 0.882 and 0.856 when no test drug, or no test protein, appears in the training set. The uncalibrated fusion backbone exceeds both baselines across all three protocols. Confidence degrades far faster than accuracy as the task becomes prospective: AUROC falls by 7.3% between the easiest and the hardest protocol while expected calibration error rises by 62%. Validation-only calibration removes 82%, 55% and 43% of that error while changing AUROC by less than 0.002. An explicit token-to-residue late-interaction variant, tested under the identical protocol, was outperformed by pooled fusion on every split.

## Introduction

Bringing one new medicine to market takes a capitalised research and development investment estimated at a median of US1, 141.7*millionandameanof US*1,559.1 million once the cost of failed trials is accounted for [1], and only about 13.8% of therapeutics entering phase I trials are eventually approved [2]. Much of that attrition is decided long before a trial begins, at the point where a molecule is paired with a protein: candidates fail because the intended target does not respond, or because an unanticipated off-target does [3,4]. The arithmetic of the search is unforgiving. The 1,578 drugs approved by the US Food and Drug Administration act through only 893 distinct biomolecular targets, of which 667 are human proteins [5], whereas the space of synthetically accessible drug-like molecules has been estimated at 10^33^ structures [6]. Testing even a small fraction of that space against the human proteome is not experimentally tractable, which is why computational prioritisation of drug–target interactions, and the repurposing programmes that depend on it [7], now sit early in preclinical decision making.

Curated interaction resources [8–10] have made supervised interaction prediction possible at scale, and a decade of sequence-based and graph-based architectures has followed: convolutional encoders of SMILES strings and amino-acid sequences [11], graph neural networks over molecular structure [12,13], self-attention over compound and protein tokens [14], substructure-level interaction transformers [15], and consolidated benchmarking libraries [16,17]. Reported accuracy on random splits of these benchmarks is now high enough that the headline numbers carry limited information. Ligand-based classification benchmarks have been shown to reward memorisation of scaffold and target identity rather than generalisation [18,19], with performance collapsing once the evaluation removes that shortcut. The field has responded with cold-start protocols in which no test drug, or no test protein, is seen during training [15,20], and those protocols are now the meaningful test of whether a model has learned anything transferable.

Self-supervised pretraining has also transformed how molecules and proteins can be represented. Protein language models trained on hundreds of millions of sequences recover secondary and tertiary structural features without supervision [21] and support atomic-level structure prediction directly from sequence [22], approaching the performance of alignment-based systems [23]. Their learned embeddings can also transfer to downstream property prediction tasks. Chemical language models trained on large SMILES corpora show similar capabilities for small molecules [24,25]. Reusing these fixed representations decouples computationally expensive pretraining from the limited labelled interaction data available for downstream tasks. However, predictive accuracy alone does not establish whether the resulting scores are probabilistically calibrated. For example, a predicted interaction score of 0.8 does not necessarily imply that the pair has an 80% probability of interacting.

For interaction prediction the answer matters as much as the ranking. A screening campaign commits reagents, protein preparations and assay time against a predicted probability, and the calibration of that probability determines how many of those commitments are wasted. Modern neural classifiers are systematically overconfident [26], calibration has been described as the neglected component of predictive analytics in the clinical literature [27], and uncertainty quantification remains under-reported across drug design [28]. Proper scoring rules for probabilistic forecasts have been available since 1950 [29], yet expected calibration error and the Brier score are almost never reported in this literature, including by the studies that have translated into experimental discovery [30,31]. A model that ranks well but whose probabilities are unfaithful can produce a shortlist and cannot say how far down it to go.

Here we propose AEGIS-DTI, an interaction prediction framework built so that both properties are measured. Two frozen foundation encoders, ChemBERTa for the drug SMILES string [25] and ESM-2 for the protein sequence [22], supply pooled representations that a small supervised head fuses into an interaction probability, which is then passed through a post-hoc calibrator whose form and parameters are chosen on validation data alone (Fig. 4, Fig. 5). We evaluate on the BioSNAP benchmark under three protocols of increasing difficulty, random pairing, unseen drugs and unseen proteins, reporting discrimination and probability quality side by side with seed-paired significance testing. The contribution is not the use of pretrained embeddings but a framework in which confidence is validated rather than assumed.

## Results

### Discrimination across three regimes

We trained every architecture independently on each of the three BioSNAP protocols with five random seeds, selected the backbone on validation AUPRC alone, calibrated it on validation data alone, and evaluated once on the held-out fold. Table 1 gives the composition of the corpus and confirms the cold-start properties of the two hard protocols directly from the data.

**Table 1.** Composition of the curated corpus and verification of the cold-start protocols. Fold sizes, entity counts and class balance for each of the three BioSNAP partitions, followed by the direct verification that the cold-start properties hold. The zero entries confirm that no test compound appears in unseen-drug training and no test protein appears in unseen-protein training. The two shared pairs in the random split are duplicate rows inherited from the source distribution and constitute 0.04% of that test fold.

| **Split** | **Fold** | **Pairs** | **Unique drugs** | **Unique proteins** | **Positive rate** | **Test drugs also in train** | **Test proteins also in train** | **Test pairs also in train** |
|---|---|---|---|---|---|---|---|---|
| Random | Train | 19,234 | 4,400 | 2,177 | 0.503 | — | — | — |
|  | Validation | 2,748 | 1,877 | 1,354 | 0.508 | — | — | — |
|  | Test | 5,496 | 2,962 | 1,812 | 0.504 | 2,871 / 2,962 | 1,807 / 1,812 | 2 |
| Unseen drug | Train | 19,148 | 3,588 | 2,178 | 0.498 | — | — | — |
|  | Validation | 2,736 | 1,776 | 1,347 | 0.505 | — | — | — |
|  | Test | 5,592 | 902 | 1,796 | 0.522 | 0 / 902 | 1,793 / 1,796 | 0 |
| Unseen protein | Train | 19,371 | 4,383 | 1,745 | 0.510 | — | — | — |
|  | Validation | 2,768 | 1,896 | 1,202 | 0.499 | — | — | — |
|  | Test | 5,338 | 2,931 | 436 | 0.483 | 2,827 / 2,931 | 0 / 436 | 0 |

The final calibrated model, AEGIS-FoundationFusion-Calibrated, reached a test AUROC of 0.924 (95% CI 0.922 to 0.925) and an AUPRC of 0.921 (0.917 to 0.924) on the random split (Table 2, Fig. 1). Performance fell as the protocol removed the memorisation shortcut, to an AUROC of 0.882 (0.876 to 0.887) when no test compound had been seen in training and 0.856 (0.851 to 0.860) when no test protein had been seen. The ordering of the two cold-start settings is informative: withholding proteins hurt more than withholding compounds, which is consistent with a target being the harder of the two entities to generalise across from sequence alone.

**Figure 1.**
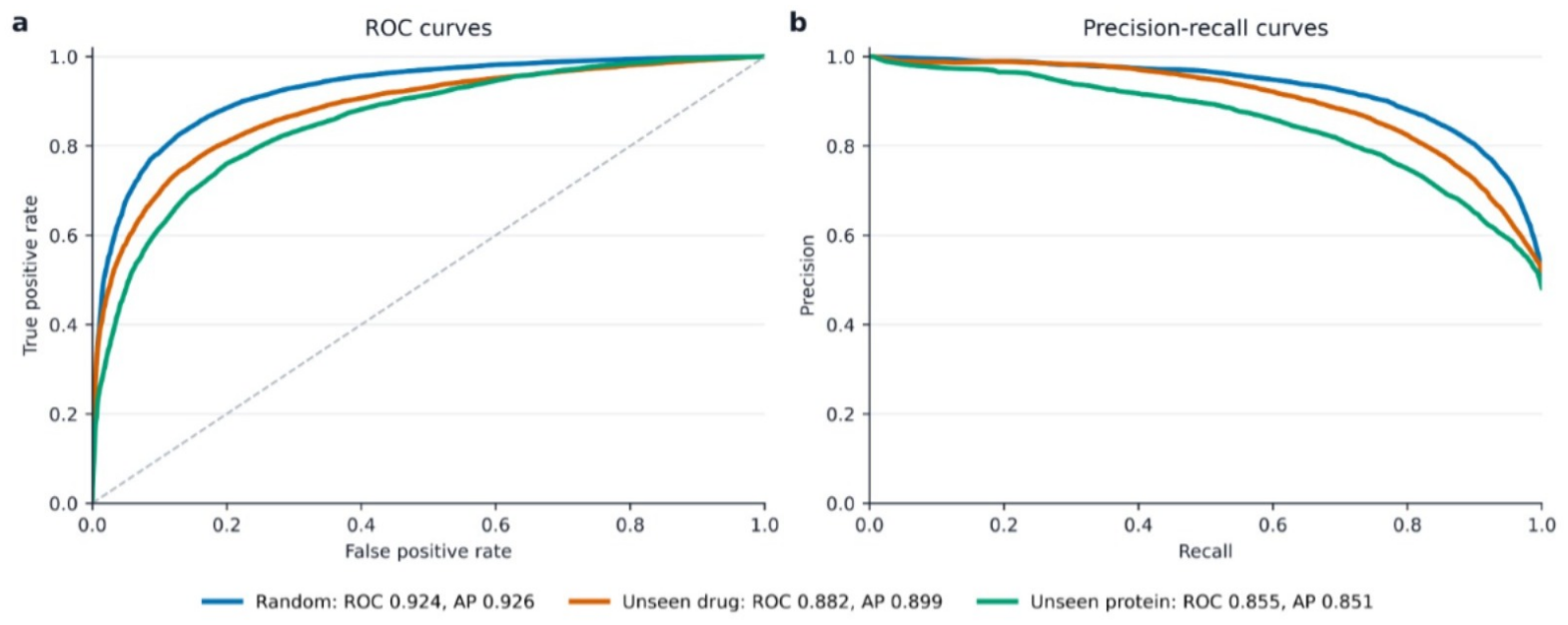
Discrimination of the final calibrated model. **A**, Receiver operating characteristic curves for AEGIS-FoundationFusion-Calibrated on the held-out test fold of each split. The dashed diagonal is chance. **B**, Precision-recall curves for the same predictions. Predictions are pooled across the five training seeds to give a single curve per split, so the AUROC and average precision printed in the legend are pooled values and differ in the third decimal from the seed-averaged means in Table 2. Discrimination declines monotonically with the difficulty of the generalisation regime, and the ordering of the two cold-start protocols is preserved in both panels.

**Table 2.**
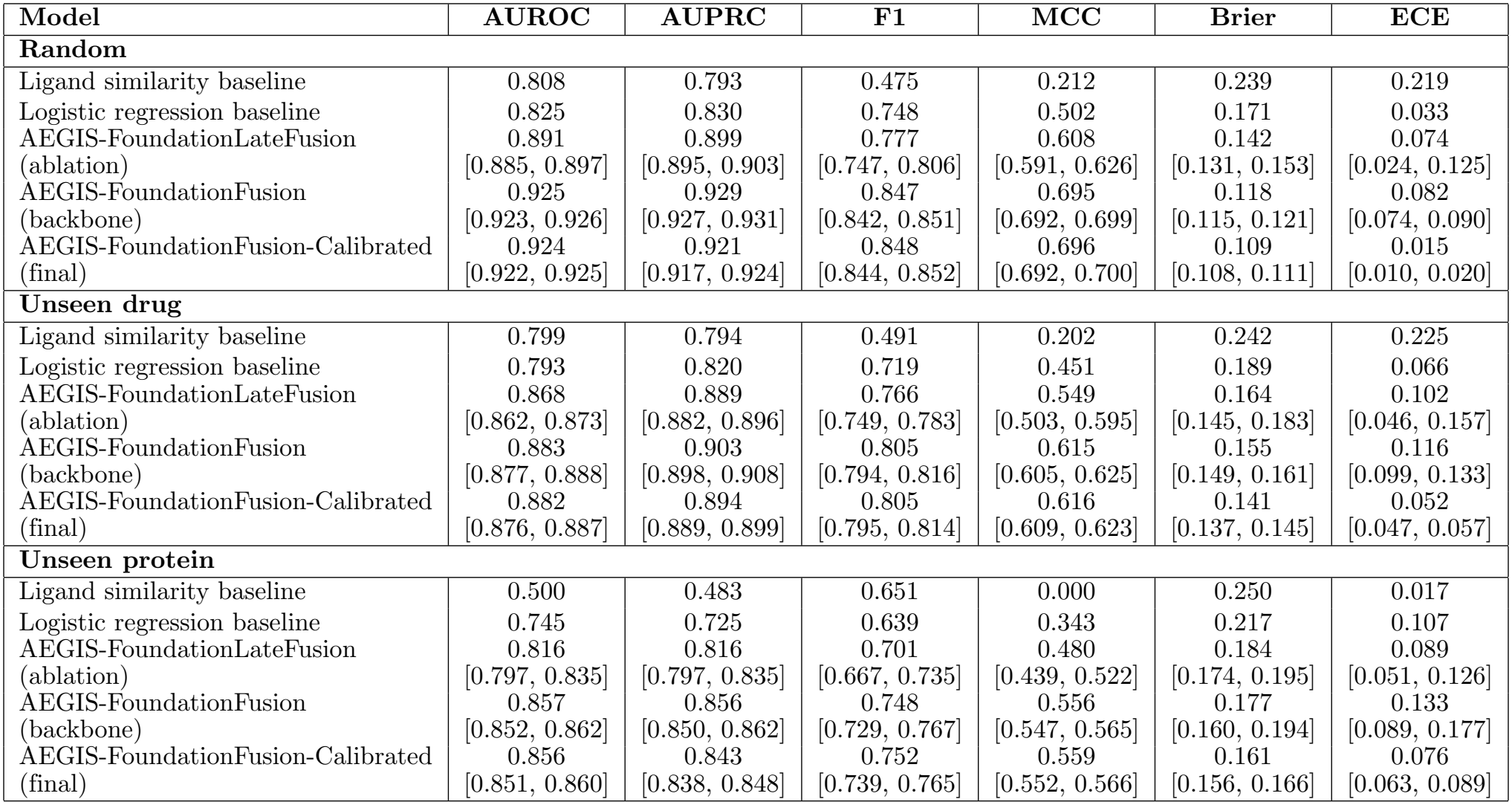
Test performance of all models on all three splits. Mean over five training seeds with the 95% Student-t confidence interval on the mean in brackets. The ligand-similarity and logistic baselines are deterministic given a split and refit to the identical solution for every seed, so their seed-to-seed spread is exactly zero and they are reported as bare means. Higher is better for AUROC, AUPRC, F1 and MCC; lower is better for the Brier score and the expected calibration error. The unseen-protein ligand-similarity row is degenerate: that baseline assigns every pair the same neutral score there, which is why its AUROC is exactly 0.500 and its MCC exactly 0.

| **Model** | **AUROC** | **AUPRC** | **F1** | **MCC** | **Brier** | **ECE** |
|---|---|---|---|---|---|---|
| **Random** |  |  |  |  |  |  |
| Ligand similarity baseline | 0.808 | 0.793 | 0.475 | 0.212 | 0.239 | 0.219 |
| Logistic regression baseline | 0.825 | 0.830 | 0.748 | 0.502 | 0.171 | 0.033 |
| AEGIS-FoundationLateFusion<br>(ablation) | 0.891<br>[0.885, 0.897] | 0.899<br>[0.895, 0.903] | 0.777<br>[0.747, 0.806] | 0.608<br>[0.591, 0.626] | 0.142<br>[0.131, 0.153] | 0.074<br>[0.024, 0.125] |
| AEGIS-FoundationFusion<br>(backbone) | 0.925<br>[0.923, 0.926] | 0.929<br>[0.927, 0.931] | 0.847<br>[0.842, 0.851] | 0.695<br>[0.692, 0.699] | 0.118<br>[0.115, 0.121] | 0.082<br>[0.074, 0.090] |
| AEGIS-FoundationFusion-Calibrated<br>(final) | 0.924<br>[0.922, 0.925] | 0.921<br>[0.917, 0.924] | 0.848<br>[0.844, 0.852] | 0.696<br>[0.692, 0.700] | 0.109<br>[0.108, 0.111] | 0.015<br>[0.010, 0.020] |
| **Unseen drug** |  |  |  |  |  |  |
| Ligand similarity baseline | 0.799 | 0.794 | 0.491 | 0.202 | 0.242 | 0.225 |
| Logistic regression baseline | 0.793 | 0.820 | 0.719 | 0.451 | 0.189 | 0.066 |
| AEGIS-FoundationLateFusion<br>(ablation) | 0.868<br>[0.862, 0.873] | 0.889<br>[0.882, 0.896] | 0.766<br>[0.749, 0.783] | 0.549<br>[0.503, 0.595] | 0.164<br>[0.145, 0.183] | 0.102<br>[0.046, 0.157] |
| AEGIS-FoundationFusion<br>(backbone) | 0.883<br>[0.877, 0.888] | 0.903<br>[0.898, 0.908] | 0.805<br>[0.794, 0.816] | 0.615<br>[0.605, 0.625] | 0.155<br>[0.149, 0.161] | 0.116<br>[0.099, 0.133] |
| AEGIS-FoundationFusion-Calibrated<br>(final) | 0.882<br>[0.876, 0.887] | 0.894<br>[0.889, 0.899] | 0.805<br>[0.795, 0.814] | 0.616<br>[0.609, 0.623] | 0.141<br>[0.137, 0.145] | 0.052<br>[0.047, 0.057] |
| **Unseen protein** |  |  |  |  |  |  |
| Ligand similarity baseline | 0.500 | 0.483 | 0.651 | 0.000 | 0.250 | 0.017 |
| Logistic regression baseline | 0.745 | 0.725 | 0.639 | 0.343 | 0.217 | 0.107 |
| AEGIS-FoundationLateFusion<br>(ablation) | 0.816<br>[0.797, 0.835] | 0.816<br>[0.797, 0.835] | 0.701<br>[0.667, 0.735] | 0.480<br>[0.439, 0.522] | 0.184<br>[0.174, 0.195] | 0.089<br>[0.051, 0.126] |
| AEGIS-FoundationFusion<br>(backbone) | 0.857<br>[0.852, 0.862] | 0.856<br>[0.850, 0.862] | 0.748<br>[0.729, 0.767] | 0.556<br>[0.547, 0.565] | 0.177<br>[0.160, 0.194] | 0.133<br>[0.089, 0.177] |
| AEGIS-FoundationFusion-Calibrated<br>(final) | 0.856<br>[0.851, 0.860] | 0.843<br>[0.838, 0.848] | 0.752<br>[0.739, 0.765] | 0.559<br>[0.552, 0.566] | 0.161<br>[0.156, 0.166] | 0.076<br>[0.063, 0.089] |

The fusion backbone exceeded both baselines across all three protocols. On the random split the model improved on the logistic baseline by 0.099 AUROC (bootstrap 95% CI 0.098 to 0.100) and on the ligand-similarity baseline by 0.116 (0.115 to 0.117). The gap widened rather than narrowed in the hardest setting, reaching 0.112 AUROC over the logistic baseline (0.110 to 0.116) and 0.357 over ligand similarity (0.355 to 0.361) on unseen proteins. The ligand-similarity baseline collapses to exactly chance there (AUROC 0.500) because no test target has any training ligand to compare against, so every pair receives the same neutral score; its apparent recall of 1.000 and its low expected calibration error of 0.017 in that row are artefacts of predicting a single constant and should not be read as competitive (Table 2, Table 3).

**Table 3.** Threshold metrics at an operating point of 0.5. Accuracy, precision, recall and F1 for every model on each split, as means over five seeds with 95% Student-t confidence intervals. The recall of 1.000 for the ligand-similarity baseline on unseen proteins follows from the baseline predicting the positive class for every pair, and is not a competitive result. Calibration leaves these metrics essentially unchanged, as expected of a monotone transform of the score.

| **Model** | **Accuracy** | **Precision** | **Recall** | **F1** |
|---|---|---|---|---|
| **Random** |  |  |  |  |
| Ligand similarity baseline | 0.592 | 0.677 | 0.366 | 0.475 |
| Logistic regression baseline | 0.751 | 0.764 | 0.732 | 0.748 |
| AEGIS-FoundationLateFusion (ablation) | 0.797<br>[0.782, 0.812] | 0.872<br>[0.836, 0.908] | 0.703<br>[0.633, 0.774] | 0.777<br>[0.747, 0.806] |
| AEGIS-FoundationFusion (backbone) | 0.847<br>[0.845, 0.849] | 0.858<br>[0.845, 0.871] | 0.835<br>[0.815, 0.856] | 0.847<br>[0.842, 0.851] |
| AEGIS-FoundationFusion-Calibrated (final) | 0.848<br>[0.846, 0.850] | 0.855<br>[0.843, 0.867] | 0.841<br>[0.822, 0.860] | 0.848<br>[0.844, 0.852] |
| **Unseen drug** |  |  |  |  |
| Ligand similarity baseline | 0.583 | 0.677 | 0.386 | 0.491 |
| Logistic regression baseline | 0.723 | 0.763 | 0.680 | 0.719 |
| AEGIS-FoundationLateFusion (ablation) | 0.766<br>[0.740, 0.792] | 0.816<br>[0.716, 0.916] | 0.738<br>[0.607, 0.868] | 0.766<br>[0.749, 0.783] |
| AEGIS-FoundationFusion (backbone) | 0.806<br>[0.799, 0.812] | 0.845<br>[0.826, 0.864] | 0.769<br>[0.735, 0.803] | 0.805<br>[0.794, 0.816] |
| AEGIS-FoundationFusion-Calibrated (final) | 0.806<br>[0.801, 0.811] | 0.846<br>[0.832, 0.861] | 0.768<br>[0.739, 0.796] | 0.805<br>[0.795, 0.814] |
| **Unseen protein** |  |  |  |  |
| Ligand similarity baseline | 0.483 | 0.483 | 1.000 | 0.651 |
| Logistic regression baseline | 0.672 | 0.682 | 0.600 | 0.639 |
| AEGIS-FoundationLateFusion (ablation) | 0.737<br>[0.717, 0.757] | 0.780<br>[0.720, 0.840] | 0.642<br>[0.562, 0.722] | 0.701<br>[0.667, 0.735] |
| AEGIS-FoundationFusion (backbone) | 0.776<br>[0.769, 0.783] | 0.819<br>[0.796, 0.841] | 0.690<br>[0.644, 0.736] | 0.748<br>[0.729, 0.767] |
| AEGIS-FoundationFusion-Calibrated (final) | 0.778<br>[0.773, 0.782] | 0.817<br>[0.798, 0.835] | 0.697<br>[0.662, 0.733] | 0.752<br>[0.739, 0.765] |

Threshold-dependent behaviour at an operating point of 0.5 followed the same ordering (Table 3). The final model reached an F1 of 0.848 (0.844 to 0.852), 0.805 (0.795 to 0.814) and 0.752 (0.739 to 0.765) across the three protocols, with precision consistently exceeding recall in the two cold-start settings, so the model becomes conservative rather than indiscriminate as the task hardens.

### Explicit late interaction does not help

The late-interaction variant was specified in advance to test whether explicit token-to-residue matching adds information beyond pooled fusion. It did not. Pooled fusion had the higher mean validation AUPRC on all three splits (0.931, 0.927 and 0.928 against 0.902, 0.898 and 0.898) and won in each of the 15 individual split-by-seed comparisons, so it was the backbone carried forward everywhere. The same ordering held on test data, where pooled fusion exceeded late fusion by 0.034 AUROC on the random split (bootstrap 95% CI 0.031 to 0.038, BH-adjusted paired t-test P = 0.00013), by 0.015 on unseen drugs (0.010 to 0.020, P = 0.0077) and by 0.041 on unseen proteins (0.029 to 0.053, P = 0.0045). The late-interaction variant was also markedly less stable across seeds, with a 95% confidence interval on unseen-protein AUROC roughly four times wider than that of pooled fusion (0.797 to 0.835 against 0.852 to 0.862). We therefore report explicit late interaction as a negative architectural result in this setting rather than as a component of the proposed method.

### Miscalibration grows under shift

Discrimination and confidence did not degrade at the same rate. Between the random and unseen-protein protocols the uncalibrated backbone lost 7.3% of its AUROC in relative terms, from 0.925 to 0.857, while its expected calibration error rose by 62%, from 0.082 to 0.133 (Table 2). The model remained a competent ranker under distribution shift and became a substantially worse probability estimator.

The reliability diagrams show what form that failure takes (Fig. 2a). Before calibration the curve lies above the diagonal at low predicted probability and falls below it at the high end on all three splits, so the uncalibrated scores are compressed toward the centre of the range: pairs scored near the bottom of the scale interact more often than the score states, and pairs scored near the top interact less often. The displacement is modest on the random split and grows through the two cold-start protocols, with the unseen-protein curve sitting above the diagonal across most of the mid-range. The class-conditional score distributions tell the same story from the other direction (Fig. 2b): on the random split the two classes concentrate at opposite ends of the probability axis with little mass in between, whereas on unseen proteins the interacting class spreads across the middle and overlaps the non-interacting class substantially below 0.25.

**Figure 2.**
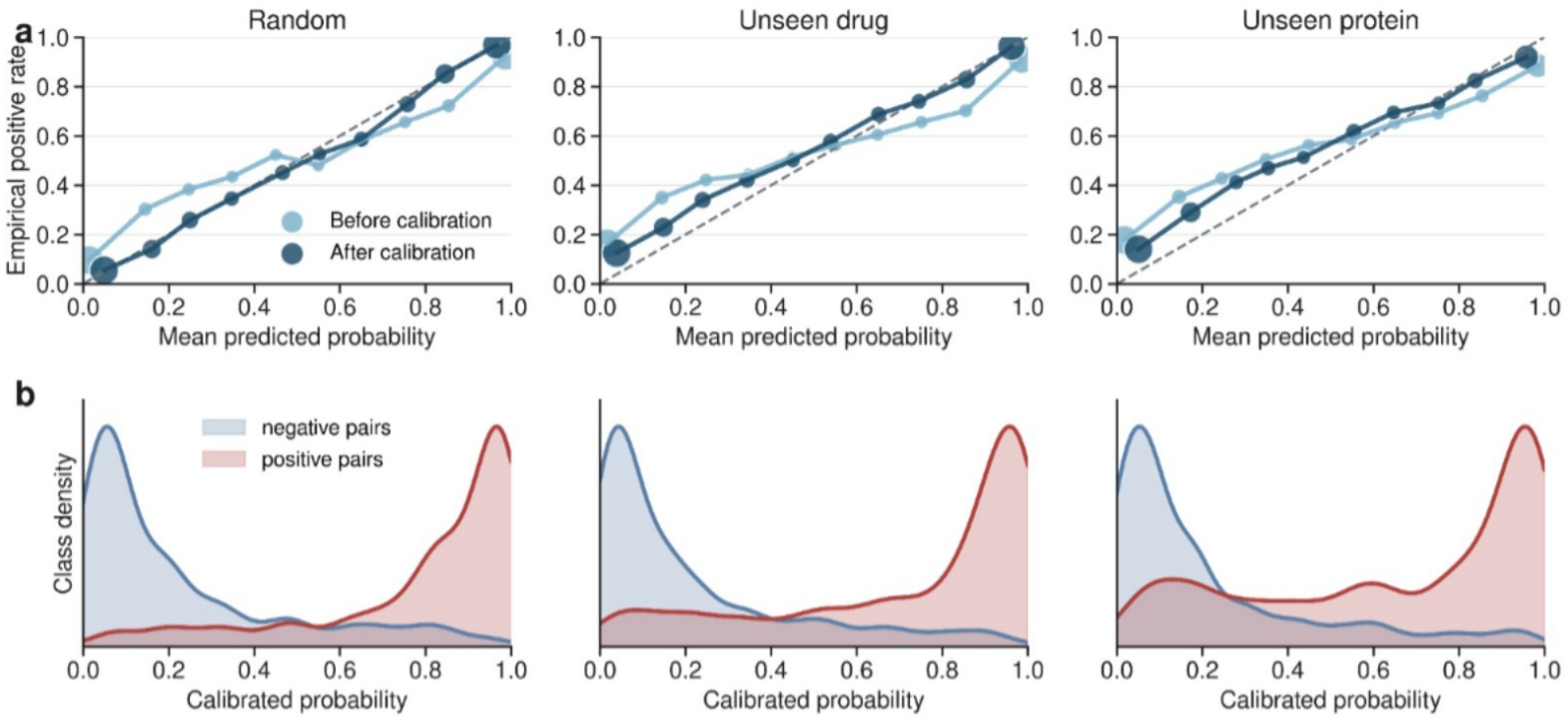
Calibration and class separation of the final model. **a**, Reliability diagrams for each split, showing the empirical positive rate against the mean predicted probability within each of 10 equal-width bins, before and after validation-only isotonic calibration. Marker area is proportional to the number of test pairs falling in that bin. The dashed diagonal is perfect calibration. Before calibration the curve lies above the diagonal at low predicted probability and below it at high predicted probability on every split, indicating scores compressed toward the centre of the range; the displacement grows with the difficulty of the protocol. After calibration the curves track the diagonal closely. **b**, Distribution of calibrated probabilities separately for interacting and non-interacting test pairs. Separation is near-complete on the random split and degrades through the cold-start protocols, most visibly for unseen proteins, where the interacting class spreads across the middle of the range and overlaps the non-interacting class below 0.25.

### Calibration improves probability quality

Post-hoc calibration, fitted on validation predictions only, removed most of this error. Isotonic regression was selected over Platt scaling by validation Brier score in all 15 split-by-seed runs. Expected calibration error fell from 0.082 to 0.015 on the random split, from 0.116 to 0.052 on unseen drugs and from 0.133 to 0.076 on unseen proteins (Fig. 3a, Table 2), reductions of 82%, 55% and 43%. All three improvements were significant after Benjamini–Hochberg correction (BH-adjusted paired t-test P = 0.00017, 0.00096 and 0.0106). The Brier score, which is sensitive to both calibration and refinement, improved in parallel on every split, from 0.118 to 0.109, 0.155 to 0.141 and 0.177 to 0.161, again significant throughout (P = 0.0019, 0.0025 and 0.0235). Binary cross-entropy, computed separately from the saved predictions, improved by a similar margin (Fig. 3b). After calibration the reliability curves track the diagonal closely on all three protocols (Fig. 2a).

**Figure 3.**
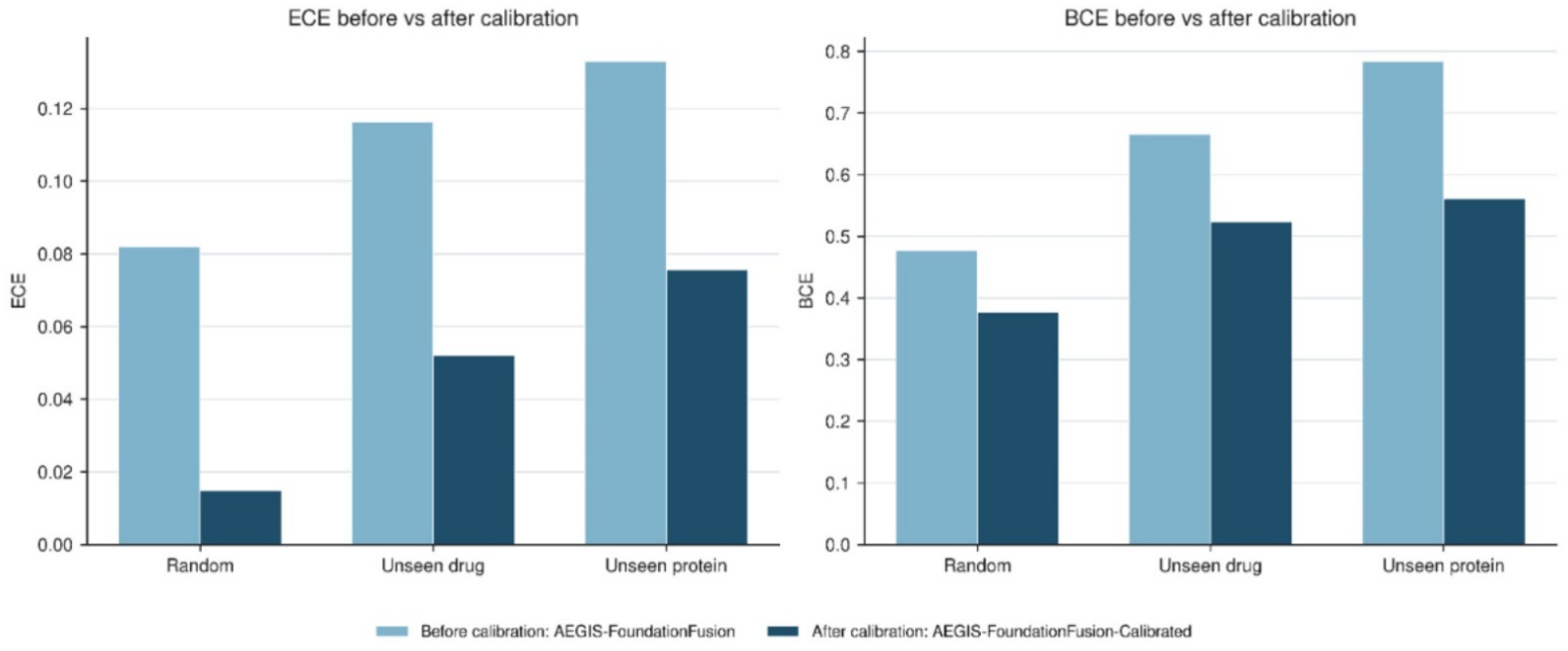
Effect of validation-only calibration on probability quality. Expected calibration error (**a**) and binary cross-entropy (**b**) for AEGIS-FoundationFusion before and after isotonic calibration, per split, as means over five training seeds. Lower is better in both panels. Expected calibration error uses 10 equal-width bins. Calibration was fitted on validation predictions only and never on test data. Binary cross-entropy is the training objective rather than a reported test metric and was recomputed from the saved predictions with probabilities clipped to [10*^−^*^15^, 1 *−* 10*^−^*^15^]; because isotonic regression emits exact 0 and 1, the calibrated bar in **b** shifts by roughly 0.04 between a clipping constant of 10*^−^*^15^ and 10*^−^*^6^, whereas the expected calibration error in **a** has no such dependence.

Two features of this result deserve emphasis. First, calibration was most effective where the model was already best behaved and least effective where it was needed most: the residual expected calibration error on unseen proteins, 0.076, remains five times that of the random split. A validation fold drawn from the same distribution as training can only partially anticipate the miscalibration induced by a target the model has never seen. Second, the benefit is concentrated in the low and high tails of the probability range, where the uncalibrated compression was largest.

### Calibration preserves discrimination

Because both calibrators considered are monotone transforms of the score, threshold-free ranking metrics should be almost unchanged by calibration. They were. AUROC moved by 0.0010, 0.0008 and 0.0014 across the three protocols, in every case a decrease of less than 0.002 and smaller than the seed-to-seed confidence interval (Table 2). Threshold metrics at 0.5 were similarly stable, with F1 changing by 0.001, 0.000 and 0.004 and the Matthews correlation coefficient by 0.001, 0.001 and 0.003. AUPRC decreased slightly more, by 0.008, 0.009 and 0.013, which is expected because isotonic regression produces tied probabilities within its fitted plateaus and average precision is sensitive to ties.

The practical reading is that the calibrated model and the backbone are statistically indistinguishable on the metrics that measure ranking and thresholded accuracy, and clearly separated on the metrics that measure probability quality. We therefore do not present calibration as an accuracy improvement. It buys a different property, at essentially no cost to the one already in hand.

### Statistical support and sensitivity

All comparisons were paired across the five training seeds and corrected with the Benjamini–Hochberg procedure at a false discovery rate of 0.05. Every comparison in the study, covering both baselines, the architectural ablation and the calibration contrast, reached significance on the BH-adjusted paired t-test (Table 4). No comparison reached significance on the Wilcoxon signed-rank test, and this carries no information: with five paired observations the smallest attainable two-sided Wilcoxon P value is 0.0625, above any conventional threshold, so the test cannot reject regardless of effect size. Because the five seeds quantify training stochasticity rather than independent test samples, we interpret these seed-paired tests as sensitivity analyses and place greater emphasis on the effect sizes and confidence intervals.

**Table 4.** Seed-paired statistical comparisons. Every comparison is paired across the five training seeds (n = 5). The mean difference is reported with a bootstrap 95% confidence interval from 10,000 resamples, the Cohen’s d for paired samples and the Benjamini–Hochberg adjusted P value of the paired two-sided t-test at a false discovery rate of 0.05. The Wilcoxon signed-rank test is omitted from this table because with n = 5 its smallest attainable two-sided P value is 0.0625, so it cannot reach significance for any comparison. The large values of Cohen’s d reflect a very small seed-to-seed standard deviation rather than large raw differences, and the mean differences and their intervals should be read in preference to them.

| **Comparison** | **Split** | **Metric** | **Mean difference** | **Bootstrap 95% CI** | **Cohen's d** | **BH-adjusted P** |
|---|---|---|---|---|---|---|
| Backbone vs logistic baseline | Random | AUROC | +0.0993 | [+0.0982, +0.1003] | 75.7 | < 0.0001 |
|  | Random | AUPRC | +0.0986 | [+0.0975, +0.0994] | 76.8 | < 0.0001 |
|  | Unseen drug | AUROC | +0.0892 | [+0.0857, +0.0921] | 21.0 | < 0.0001 |
|  | Unseen drug | AUPRC | +0.0823 | [+0.0788, +0.0852] | 19.9 | < 0.0001 |
|  | Unseen protein | AUROC | +0.1122 | [+0.1085, +0.1157] | 28.3 | < 0.0001 |
|  | Unseen protein | AUPRC | +0.1310 | [+0.1275, +0.1351] | 27.5 | < 0.0001 |
| Backbone vs ligand similarity | Random | AUROC | +0.1163 | [+0.1153, +0.1173] | 88.7 | < 0.0001 |
|  | Random | AUPRC | +0.1365 | [+0.1354, +0.1373] | 106.3 | < 0.0001 |
|  | Unseen drug | AUROC | +0.0833 | [+0.0797, +0.0862] | 19.6 | < 0.0001 |
|  | Unseen drug | AUPRC | +0.1086 | [+0.1051, +0.1115] | 26.2 | < 0.0001 |
|  | Unseen protein | AUROC | +0.3570 | [+0.3552, +0.3606] | 89.9 | < 0.0001 |
|  | Unseen protein | AUPRC | +0.3730 | [+0.3695, +0.3770] | 78.4 | < 0.0001 |
| Backbone vs late-fusion ablation | Random | AUROC | +0.0338 | [+0.0306, +0.0376] | 7.5 | 0.00013 |
|  | Random | AUPRC | +0.0304 | [+0.0283, +0.0330] | 10.2 | < 0.0001 |
|  | Unseen drug | AUROC | +0.0151 | [+0.0100, +0.0202] | 2.3 | 0.0077 |
|  | Unseen drug | AUPRC | +0.0139 | [+0.0095, +0.0198] | 2.0 | 0.0112 |
|  | Unseen protein | AUROC | +0.0409 | [+0.0292, +0.0526] | 2.7 | 0.0045 |
|  | Unseen protein | AUPRC | +0.0402 | [+0.0289, +0.0504] | 2.9 | 0.0036 |
| Calibrated vs uncalibrated | Random | ECE | -0.0669 | [-0.0749, -0.0590] | -6.8 | 0.00017 |
|  | Random | Brier | -0.0085 | [-0.0104, -0.0068] | -3.6 | 0.0019 |
|  | Unseen drug | ECE | -0.0641 | [-0.0747, -0.0529] | -4.3 | 0.00096 |
|  | Unseen drug | Brier | -0.0141 | [-0.0173, -0.0107] | -3.3 | 0.0025 |
|  | Unseen protein | ECE | -0.0572 | [-0.0788, -0.0357] | -2.1 | 0.0106 |
|  | Unseen protein | Brier | -0.0162 | [-0.0242, -0.0082] | -1.6 | 0.0235 |

The standardised effect sizes are very large, with Cohen’s d exceeding 75 for several baseline comparisons, but this reflects an extremely small seed-to-seed standard deviation rather than large raw differences, and the mean differences and their bootstrap intervals are the quantities that should be read. The narrowest margin in the study is the pooled-versus-late-fusion contrast on unseen drugs, where the mean AUROC difference is 0.015 with a bootstrap interval of 0.010 to 0.020, and the widest is the ligand-similarity contrast on unseen proteins, where the baseline is at chance by construction.

## Discussion

We set out to test whether reusing two frozen foundation encoders can support drug–target interaction prediction that is both accurate and honest about its own confidence, and to measure the second property with the same care normally given to the first. Three findings follow from that design.

The first is that pooled fusion of fixed pretrained representations is a strong predictor, and that its advantage over classical baselines does not disappear when the evaluation removes the memorisation shortcut. On unseen proteins the margin over the logistic baseline was larger, not smaller, than on the random split. Because both encoders are frozen and only a three-layer head is trained, this is a statement about what the pretrained representations already contain rather than about an architecture learned end to end, and it suggests that a substantial part of what interaction models learn from scratch is recoverable from sequence-level pretraining alone.

The second finding is negative, and we think it is the more interesting of the two architectural results. Explicit token-to-residue late interaction, a design motivated by the physical intuition that binding is local, did not improve on simple concatenation of pooled vectors on any split, and was considerably less stable across seeds. We would not generalise this to all late-interaction architectures. In this implementation the similarity matrix is computed between linear projections of ChemBERTa tokens and ESM-2 residues into a shared 128-dimensional space, with no structural supervision to tell the projection which residues form a pocket, and it is then summarised into seven scalars. That is a narrow channel through which to pass local information, and the additional parameters must be fitted on roughly 19,000 training pairs. The plausible reading is that explicit interaction terms need either structural supervision or considerably more data to earn their cost, not that locality is unimportant.

The third finding is the one with the clearest operational consequence. Accuracy and calibration degraded at very different rates under distribution shift: a 7.3% relative loss in AUROC was accompanied by a 62% relative rise in expected calibration error. A model evaluated only on AUROC would appear to be holding up reasonably well against unseen targets while its probabilities had become considerably less trustworthy. Since the decision a screening team actually makes is where to stop on a ranked list, and that decision is made against a confidence value, reporting only rank-based metrics hides exactly the degradation that matters for use. Validation-only calibration substantially repaired this, and did so without measurable cost to ranking, which makes it difficult to argue against including as a default step. That the fix is cheap and standard is part of the point: the finding is not that isotonic regression is remarkable but that the problem it solves is going unreported.

Several limitations bound these conclusions. The study uses a single benchmark, and BioSNAP’s negative pairs are inherited from the distribution we evaluated on rather than constructed here; benchmark composition is known to introduce biases that can flatter structure-based and ligand-based models alike [32], so agreement across independent benchmarks would strengthen the result. Both encoders are frozen, so we cannot separate the contribution of the representations from what end-to-end fine-tuning would add. Five seeds give tight intervals on the mean but leave the Wilcoxon test unable to reject by construction, and the expected calibration error itself depends on the choice of 10 equal-width bins. The residual calibration error on unseen proteins, four to five times that on the random split, is a real limit of post-hoc correction fitted on a validation fold that does not contain the shift it is meant to anticipate. Finally, no prediction here has been tested prospectively in an assay, which is the only evidence that ultimately settles whether a calibrated probability means what it claims.

Those limits point to the natural next steps. Calibration under shift is better addressed by methods that carry a distribution-free guarantee, and conformal prediction supplies exactly that for chemical data, at the cost of returning prediction sets rather than point probabilities [33]. Combining a calibrated score with an explicit abstention region would let a screening pipeline decline to predict on targets too far from anything it has seen, which is the regime where our residual error concentrates. Evaluating the same protocol across several benchmarks, and against models fine-tuned end to end, would establish how much of the calibration gap is a property of frozen representations specifically. We would also expect the framework to transfer directly to related tasks where a confidence value is acted on, such as off-target liability screening.

Interaction prediction has converged on a narrow set of reported metrics, and those metrics measure only half of what a prediction is used for. The evidence here is that the unmeasured half fails faster than the measured one. Reporting calibration alongside discrimination costs a validation fold and two lines of code, and it changes what a model’s output can honestly be used to decide.

## Methods

### Dataset and evaluation splits

We used the BioSNAP drug–target interaction collection [10] in the partitioned form distributed with MolTrans [15], which provides three train, validation and test partitions of the same interaction set. The files were retrieved programmatically from the MolTrans repository and were not re-derived here, so the folds are identical to those used in prior work on this benchmark and the numbers are directly comparable. The partition released as full_data is referred to throughout as the random split. Labels are binary, with 1 denoting a reported interaction; the construction of the negative pairs is a property of the MolTrans distribution rather than of this pipeline.

The three protocols differ only in how the same pairs are assigned to folds. In the random split, pairs are partitioned at random, so both partners of a test pair may have been seen during training; this measures interpolation within a known interaction network. In the unseen-drug split, the partition is constructed so that no test compound appears in training, which is the cold-start ligand setting encountered when a new chemotype enters a programme. In the unseen-protein split, no test protein appears in training, which is the cold-start target setting encountered when a newly implicated protein has no known binders.

The composition of the corpus and of every fold is given in Table 1. We verified the cold-start properties directly rather than relying on the distributors’ description: in the unseen-drug split, 0 of the 902 test drugs occur in the training fold, and in the unseen-protein split, 0 of the 436 test targets occur in the training fold. The cold-start constraint applies to the test fold only. In the unseen-protein split the 1,745 training and 436 test targets together account for all 2,181 distinct sequences, so every validation target is also a training target; in the unseen-drug split the 3,588 training and 902 test compounds account for 4,490 of the 4,510 compounds, so all but 20 validation compounds are also training compounds. The calibrator is therefore fitted on a fold that does not itself contain the shift to which it is applied, a point we return to in the Discussion. The cold-start constraint applies to the test fold only. In the unseen-protein split the 1,745 training and 436 test targets together account for all 2,181 distinct sequences, so every validation target is also a training target; in the unseen-drug split the 3,588 training and 902 test compounds account for 4,490 of the 4,510 compounds, so all but 20 validation compounds are also training compounds. The calibrator is therefore fitted on a fold that does not itself contain the shift to which it is applied, a point we return to in the Discussion. One caveat should be recorded. Two drug–target pairs (DB01990 with P01877 and DB07730 with P35368, both labelled non-interacting) appear in both the training and test folds of the random split, out of 5,496 test pairs, which is 0.04% of that fold. These are duplicate rows carried over from the source split files rather than a fault in the partitioning, and at that fraction they cannot influence any reported metric. The unseen-drug and unseen-protein folds share no pairs at all.

### Data preprocessing

The nine source files contain 82,449 rows in total. Every SMILES string was parsed with RDKit and re-emitted in canonical isomeric form [34]; all 4,510 distinct input structures parsed successfully, so no row was discarded for chemical validity. Protein sequences were retained verbatim and assigned a SHA-256 identifier over the sequence string, which is used as the key for the embedding cache so that identical sequences appearing under different gene symbols are embedded once. Rows that were exact duplicates across all curated fields were removed, which eliminated 18 rows and left 82,431. Because the three protocols are different partitions of a single interaction set, this row count corresponds to 27,476 distinct drug–target pairs, and that figure, not the stacked row count, is the size of the corpus. The curated corpus comprises 4,510 unique compounds with canonical SMILES, 2,182 protein targets spanning 2,181 distinct sequences, and an overall positive rate of 0.504, so the benchmark is close to balanced and accuracy and F1 are interpretable on it.

### Molecular and protein representations

Compounds were encoded with ChemBERTa [25], using the publicly released DeepChem/ChemBERTa-77M-MLM checkpoint, with canonical SMILES tokenised to a maximum length of 256 and embeddings taken as the attention-mask-weighted mean over the final hidden states, giving a 384-dimensional vector per molecule. Proteins were encoded with ESM-2 [22], using the facebook/esm2_t30_150M_UR50D checkpoint, with sequences tokenised to a maximum length of 1,024 and embeddings taken as the mask-weighted mean over final-layer residue representations, giving a 640-dimensional vector per target.

Both encoders are frozen. No encoder parameter is updated at any point, so the study evaluates the reuse of fixed pretrained representations rather than end-to-end training, and all embeddings were precomputed once and cached. Seven physicochemical descriptors were additionally computed with RDKit for each compound (molecular weight, calculated logP, hydrogen-bond donor and acceptor counts, topological polar surface area, rotatable-bond count and heavy-atom count); these are supplied to the late-interaction variant and the logistic baseline and are not used by the proposed backbone.

### Proposed fusion backbone

AEGIS-FoundationFusion concatenates the pooled ChemBERTa and pooled ESM-2 vectors into a single 1,024-dimensional representation and maps it to an interaction logit through a feed-forward head: layer normalisation, a linear projection to 256 units with GELU activation and dropout of 0.15, a linear projection to 128 units with GELU activation and dropout of 0.15, and a linear projection to a single unit followed by a sigmoid. The architecture contains no explicit token-level or residue-level interaction term by design, so that the contribution of explicit late interaction could be assessed separately (Fig. 5a).

**Figure 4.**
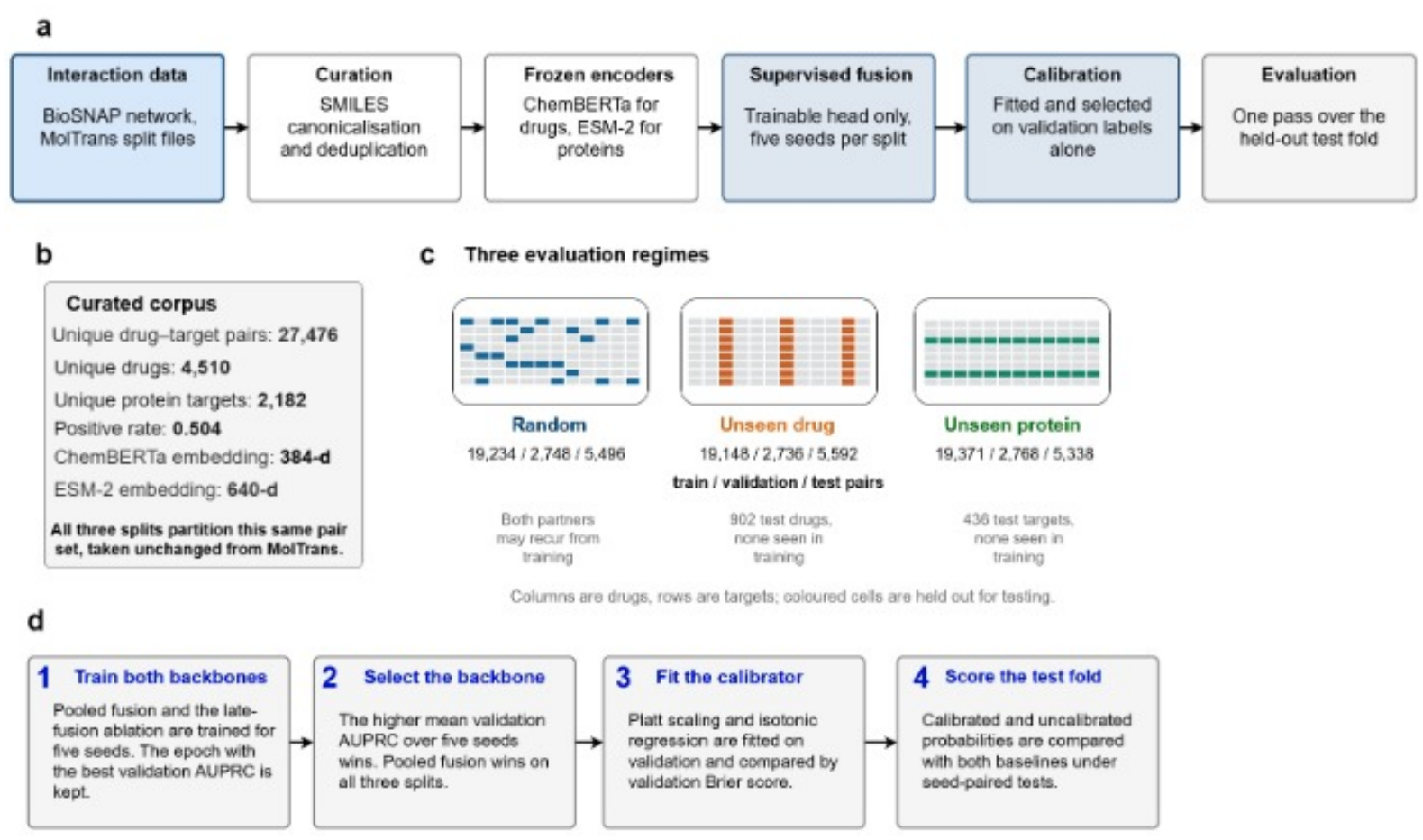
Study design and the AEGIS-DTI framework. **a**, Pipeline from the source interaction data to the held-out evaluation. Test labels enter none of the three stages bracketed beneath: neither checkpoint selection during training, nor the choice of backbone, nor the fitting of the calibrator. **b**, Composition of the curated corpus. The three protocols are different partitions of this single pair set, taken unchanged from the MolTrans distribution. **c**, The three evaluation regimes. Each grid represents drugs (columns) against targets (rows); coloured cells are held out for testing. The random split holds out pairs, the unseen-drug split holds out whole compounds and the unseen-protein split holds out whole targets. Numbers are train, validation and test pair counts. **d**, The protocol applied independently within each split, from training both candidate architectures through validation-only backbone selection and validation-only calibration to a single evaluation on the test fold.

**Figure 5.**
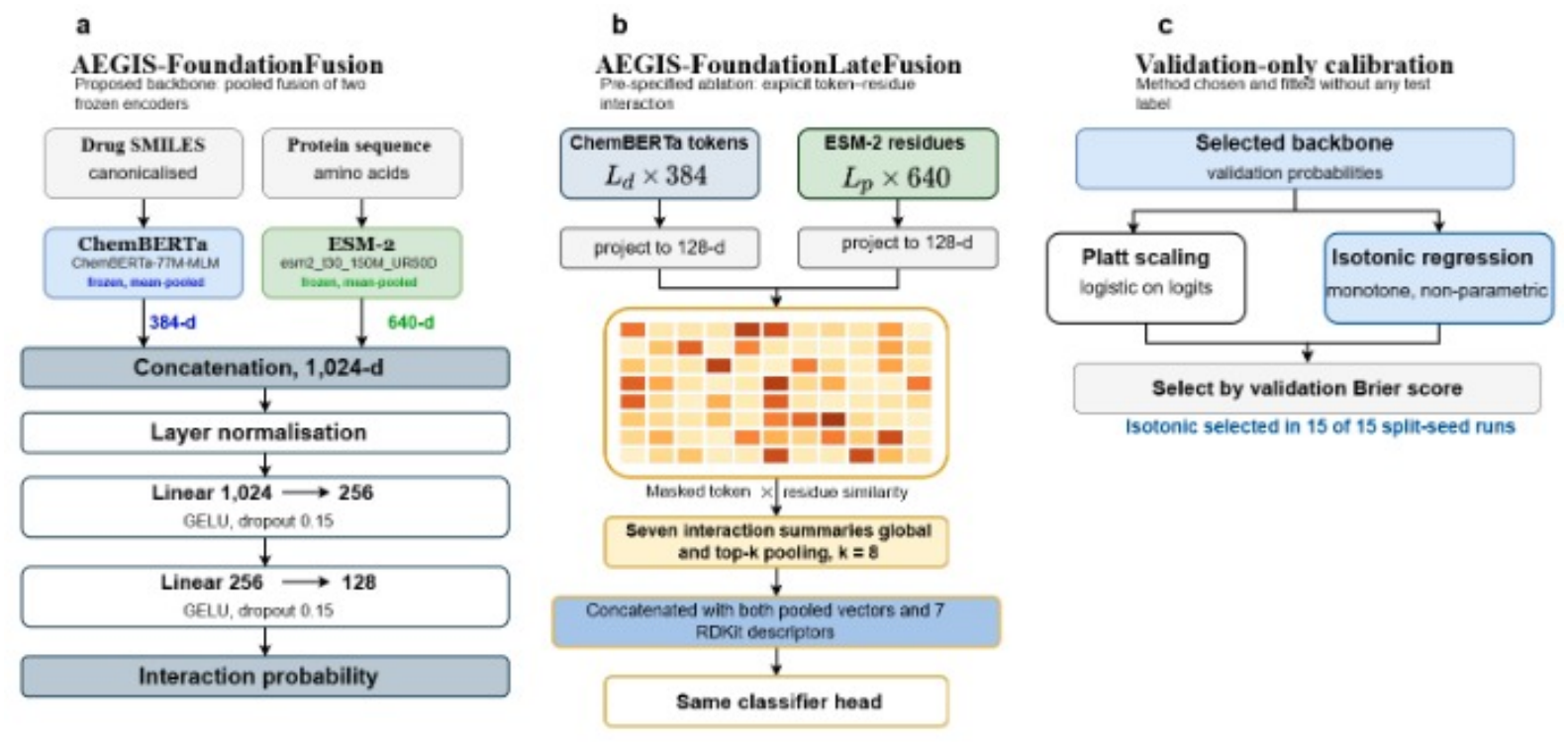
Model architecture and validation-only probability calibration. **a**, AEGIS-FoundationFusion, the proposed backbone. A canonical SMILES string and an amino-acid sequence are encoded by frozen ChemBERTa and ESM-2 models and mean-pooled to 384 and 640 dimensions respectively; the concatenated 1,024-dimensional vector passes through a three-layer head to an interaction probability. Only this head is trained. **b**, AEGIS-FoundationLateFusion, the pre-specified ablation. Per-token and per-residue embeddings are projected to a shared space and compared, and seven pooled summaries of the masked similarity matrix are concatenated with the pooled vectors and seven RDKit descriptors before an identically shaped head. Explicit late interaction did not improve on pooled fusion on any split. **c**, The calibration stage. Platt scaling and isotonic regression are both fitted to validation predictions and compared by validation Brier score; isotonic regression was selected in all 15 split and seed runs and applied unchanged to the test fold.

### Late-interaction ablation

AEGIS-FoundationLateFusion was specified in advance as an architectural ablation testing whether explicit token-to-residue interaction adds information beyond pooled fusion (Fig. 5b). Per-token ChemBERTa embeddings and per-residue ESM-2 embeddings are projected into a shared 128-dimensional space, L2-normalised, and combined into a similarity matrix scaled by the square root of the shared dimension, with invalid token and residue positions masked. Seven scalar summaries are pooled from that matrix: the global maximum, the masked global mean, the mean of the k largest entries overall, the mean over drug tokens of each token’s best residue match, the mean over residues of each residue’s best token match, the mean over drug tokens of that token’s k best residue matches, and the corresponding quantity pooled over residues, with k = 8 throughout. These seven values are concatenated with both pooled vectors and the seven RDKit descriptors and passed through a classifier head of identical shape to the backbone. This variant is reported as an ablation and is not part of the proposed model.

### Baseline models

Two baselines were included. The ligand-similarity baseline is a non-learned control: each query pair is scored by the maximum Morgan fingerprint Tanimoto similarity (radius 2, 2,048 bits [35]) between the query compound and the compounds known to interact with that same target in the training fold, and a target with no training positives receives a neutral score of 0.5. This baseline is informative in the random and unseen-drug settings and degenerate in the unseen-protein setting, where no test target has training ligands, so every pair receives 0.5; its apparent recall of 1.000 there reflects that degeneracy and not predictive skill. The logistic baseline is a weak learned control: L2-regularised logistic regression (maximum 1,000 iterations, balanced class weights) on the standardised concatenation of both pooled embeddings and the seven RDKit descriptors. Neither baseline is eligible to be selected or calibrated as the final model.

### Training procedure

Each architecture was trained independently on each split with five random seeds (42 to 46). The objective is class-weighted binary cross-entropy on the logits, with the positive class weight computed from the training fold alone, plus 0.1 times a within-target pairwise ranking term. That term takes every positive and negative pair sharing a target within a minibatch and penalises the softplus of the negative logit margin between them, which encourages correct ordering of compounds against the same protein rather than only correct global thresholding. Optimisation used AdamW at a learning rate of 2 *×* 10*^−^*^4^ with weight decay of 1 *×* 10*^−^*^4^, a batch size of 32, gradient-norm clipping at 1.0, and automatic mixed precision on CUDA. Models were trained for at most 30 epochs with early stopping after 5 epochs without improvement. Validation AUPRC was the model-selection criterion and the checkpoint retained was the epoch at which it was highest. Test labels were never consulted for checkpoint selection, and the per-run training manifests record this explicitly.

### Backbone selection

The backbone taken forward was chosen per split by the higher mean validation AUPRC across the five seeds, using validation labels only. AEGIS-FoundationFusion won on all three splits, with mean validation AUPRC of 0.931, 0.927 and 0.928 on the random, unseen-drug and unseen-protein splits against 0.902, 0.898 and 0.898 for the late-interaction variant, and it won in each of the 15 individual split and seed comparisons. Explicit late interaction therefore did not improve on pooled fusion in this setting, and we report that as a negative architectural result rather than folding the variant into the proposed method.

### Probability calibration

Calibration is applied post hoc to the selected backbone and is fitted on the validation fold only (Fig. 5c). Two standard univariate calibrators were considered: Platt scaling, implemented as logistic regression on the uncalibrated logits [36], and isotonic regression with out-of-range predictions clipped to the fitted domain [37]. Both were fitted to the validation predictions of each split and seed, and the one with the lower validation Brier score was selected, with ties resolved in favour of isotonic regression. Isotonic regression was selected in all 15 split and seed runs. The selected calibrator was then applied unchanged to the test predictions. No test label enters the choice of calibrator, its parameters or its application; the calibration manifests record this for each run. Because both calibrators are monotone transforms of the score, threshold-free ranking metrics are expected to be almost unchanged by calibration, and we report AUROC before and after as a check on that expectation. The calibrated model, AEGIS-FoundationFusion-Calibrated, is the final model reported throughout.

### Evaluation metrics

For every split, model and seed we computed AUROC and AUPRC from the predicted probabilities, and accuracy, precision, recall, F1 and the Matthews correlation coefficient at a fixed operating threshold of 0.5. Probability quality was assessed with the Brier score [29] and with expected calibration error computed over 10 equal-width confidence bins as the sample-weighted mean absolute difference between mean predicted probability and empirical positive rate within each bin [26]. Reliability diagrams use the same binning. Binary cross-entropy is the training objective and is not among the reported test metrics; where it appears in Fig. 3b it was recomputed from the saved predictions with probabilities clipped to [10*^−^*^15^, 1 *−* 10*^−^*^15^], and because isotonic regression can emit exact 0 and 1 this quantity is sensitive to the clipping constant, which is stated in that figure legend.

### Statistical analysis

All comparisons are paired across the five training seeds, so each test has n = 5 matched observations and the pairing removes seed-to-seed variance from the contrast. For each comparison we report the mean of each model, the mean difference, a paired two-sided t-test, a Wilcoxon signed-rank test, Cohen’s d for paired samples, and a bootstrap 95% confidence interval on the mean difference from 10,000 resamples with a fixed random seed. The Benjamini–Hochberg procedure [38] was applied at a false discovery rate of 0.05, separately to the t-test and to the Wilcoxon p-values, across every comparison in the analysis.

Two limitations of this design should be read alongside the results. With n = 5 the smallest attainable two-sided Wilcoxon p-value is 0.0625, so no comparison can reach significance on that test irrespective of effect size; the paired t-test is the test that carries the reported claims, and the Wilcoxon result is reported for completeness rather than as corroboration. Second, the standardised effect sizes are large because the seed-to-seed standard deviation is small, not because the raw differences are large, so mean differences and their confidence intervals should be read in preference to Cohen’s d. Confidence intervals quoted in the results tables are Student-t intervals on the mean over the five seeds, computed as the mean plus or minus t(0.975, 4) times the standard error. The ligand-similarity and logistic baselines are deterministic given a split and refit to the identical solution for every seed, so their seed-to-seed spread is exactly zero and they are reported as bare means rather than with zero-width intervals.

### Implementation and reproducibility

The pipeline is implemented in Python 3.10 with PyTorch [39] for the neural models and scikit-learn [40] for the baselines, the calibrators and the metric implementations, with RDKit for all cheminformatics. Training was performed on a single NVIDIA RTX PRO 6000 Blackwell Max-Q GPU using CUDA. All randomness is seeded per run through a single entry point covering Python, NumPy and PyTorch. Every stage writes a manifest recording the model checkpoint used, the encoder checkpoints and revisions, the selected calibrator, the epoch retained and the validation score that selected it.

## Data availability

The BioSNAP interaction data used here are publicly available through the Stanford Biomedical Network Dataset Collection [10], and the specific train, validation and test partitions are those distributed with MolTrans [15], retrieved from the public MolTrans repository.

## Notes

### Competing Interest Statement

The authors have declared no competing interest.

